# UV radiation and *MC1R* deficiency promote NRAS-mutant melanomagenesis

**DOI:** 10.64898/2026.12.22.776182

**Authors:** Valentina Posada, Emily Grieco, Brandon M. Murphy, Maryam Benouari, Craig J. Burd, Robert L. Judson-Torres, Jonathan H. Zippin, Christin E. Burd

**Affiliations:** Department of Molecular Genetics, The Ohio State University, Columbus OH; Department of Cancer Biology and Genetics, The Ohio State University, Columbus OH; Huntsman Cancer Institute, University of Utah, Salt Lake City, UT; Department of Dermatology, Massachusetts General Hospital, Harvard Medical School, Boston, MA; Department of Dermatology, University of Utah, Salt Lake City, UT; Department of Oncological Sciences, Huntsman Cancer Institute, University of Utah, Salt Lake City, UT; Englander Department of Dermatology, Weill Cornell College of Medicine, New York, NY

**Keywords:** Melanoma, UV mutagenesis, melanin, skin, pigmentation, cell proliferation, melanocyte frequency, mouse models

## Abstract

Loss-of-function (LOF) *MC1R* variants in melanocytes of the skin are associated with increased melanoma risk, altered melanin composition, and diminished protection from ultraviolet (UV) radiation. Although accumulating evidence suggests that MC1R exerts tumor suppressive effects that extend beyond pigmentation, the contribution of these functions to UV-induced melanomagenesis remains poorly defined. Here, we identify a previously unrecognized, pigment-independent role for MC1R loss that cooperates with UV exposure and oncogenic NRAS signaling to promote melanomagenesis. Using *Mc1r*-deficient, NRAS-driven mouse melanoma models, we show that loss of *Mc1r* accelerates tumor onset and growth following UV exposure. In contrast, *Mc1r* deficiency does not accelerate melanomagenesis in the absence of UV irradiation, as melanoma onset and growth are comparable among non-irradiated Mc1r-wildtype and –deficient animals. This effect is independent of pigmentation, as UV-irradiated albino and pigmented Mc1r-deficient mice exhibit comparable tumor kinetics. Despite accelerated tumorigenesis, *Mc1r* loss does not consistently increase UV-induced mutagenesis in resulting tumors, suggesting that enhanced tumor formation is not solely driven by mutational burden. Consistent with this model, Mc1r-deficiency selectively increases the frequency and proliferation of NRAS-mutant, but not wildtype, melanocytes following UV exposure. Together, these findings identify a pigment-independent function of MC1R that restrains UV-driven expansion of oncogenic melanocytes.

**Significance:** The increased melanoma risk associated with “red-hair, fair skin” (RHC) *MC1R* variants is widely attributed to reduced pigment-dependent photoprotection. Here, we identify a distinct tumor-suppressive function for *Mc1r* that is independent of pigment production. In a melanoma-prone mouse model, loss of *Mc1r* permitted UV-induced expansion of oncogenic melanocytes and enhanced melanoma development, whereas neither factor alone was sufficient to produce this effect. These findings reveal that oncogenic MAPK and UV-induced signaling cooperate in the absence of *Mc1r* to promote melanomagenesis and suggest that *MC1R* protects against melanoma through mechanisms extending beyond the prevention of UV mutagenesis.

## Introduction

The Melanocortin 1 Receptor (MC1R) is a highly polymorphic G protein-coupled receptor (GPCR) that regulates melanogenesis primarily through cyclic-AMP (cAMP)-dependent signaling (García-Borrón et al., 2014; Wolf Horrell et al., 2016). MC1R is activated by natural agonists such as α-Melanocyte Stimulating Hormone (α-MSH) and Adrenocorticotropic Hormone (ACTH) and antagonized by Agouti Signaling Protein (ASIP) (Sakai et al., 1997; Swope et al., 2012). MC1R activation promotes melanin synthesis, with loss-of-function (LOF) variants being associated with a higher ratio of red/yellow pheomelanin to brown/black eumelanin (Scott et al., 2002). Individuals with *MC1R* LOF variants often exhibit pheomelanotic, “red-hair, fair skin” (RHC) phenotypes and an increased risk of melanoma (Beaumont et al., 2005; Tagliabue et al., 2018; Zorina-Lichtenwalter et al., 2019). Although these individuals represent only 1-2% of the general population, analyses from the Yale Melanoma Genome Project (Robles-Espinoza et al., 2016a) and the TCGA cutaneous melanoma cohort (Bastiaens et al., 2001; Pasquali et al., 2015) show that more than 40% of cutaneous melanomas carry at least one RHC-associated *MC1R* allele, underscoring the potential contribution of these variants to melanomagenesis.

The increased melanoma susceptibility associated with *MC1R* RHC variants is commonly attributed to reductions in melanin photoprotection (Brenner & Hearing, 2008). Eumelanin readily absorbs UV radiation and scavenges free radicals, whereas pheomelanin provides limited photoprotection and promotes a pro-oxidative cellular environment (Morgan et al., 2013; Tanaka et al., 2018). Consequently, pheomelanin-rich melanocytes show enhanced formation of cyclobutane pyrimidine dimers (CPDs), including ‘dark’ CPD lesions that continue to form hours after UV exposure (Premi, 2020; Premi et al., 2015). Consistent with these genotoxic effects, melanomas arising in individuals with one or more RHC-associated *MC1R* variants have a higher mutational burden (Robles-Espinoza et al., 2016) than tumors lacking such alleles. However, despite expected differences in pigmentation and UV protection, mutational burden is comparable between melanomas from individuals with one compared to two RHC-associated *MC1R* alleles (Robles-Espinoza et al., 2016). This disconnect between pigmentation and mutational burden suggests that impaired UV shielding and increased mutagenesis alone may not fully explain the elevated melanoma susceptibility associated with MC1R dysfunction. Accumulating evidence suggests that MC1R possesses tumor-suppressive functions that extend beyond its established role in melanin synthesis and UV photoprotection. Not all *MC1R* polymorphisms impair cAMP signaling or confer the RHC phenotype, yet several remain strongly associated with melanoma risk, suggesting that mechanisms beyond pigmentation contribute to disease susceptibility (Cerdido et al., 2023a; Moore et al., 2021; Valverde et al., 1995). Consistent with this possibility, *Mc1r* deficiency accelerates melanoma development in a BRAF-driven mouse model even in the absence of UV exposure (Mitra et al., 2012). These mice also exhibit increased cutaneous reactive oxygen species (ROS) and oxidative damage without UV exposure, implicating altered redox homeostasis as a potential driver of tumorigenesis in the absence of UV (Mitra et al., 2012). Mechanistically, MC1R signaling extends beyond canonical cAMP-dependent pathways to regulate melanocyte survival, stress responses, DNA repair, and proliferation (Herraiz et al., 2017; Thomas et al., 2018). Moreover, MC1R expression is not restricted to melanocytes, and receptor activation has been implicated in the regulation of metabolism and immune responses (Guida et al., 2022). Collectively, these findings suggest that MC1R influences melanoma susceptibility through both pigment-dependent and pigment-independent mechanisms and highlight the need to define how these pathways contribute to melanoma risk.

Here, we investigated the role of MC1R loss in melanomagenesis using a genetically defined (*TN*) mouse model combining conditional, melanocyte-specific Nras^Q61R^ expression with *Mc1r* LOF (*Mc1r^e/e^*); (*Mc1r^e^* Jackson Labs #000060; (Robbins et al., 1993a) (**Figure 1A**)). The *TN* model provides a biologically relevant platform for studying melanomagenesis, as NRAS^Q61R^ mutations arise early and are frequently detected in benign and congenital nevi (Akbani et al., 2015; Bauer et al., 2007; Roh et al., 2015). We find that Mc1r deficiency accelerates melanoma onset in the context of UV exposure, but independent of pigment production. We further demonstrate that tumors from *Mc1r^e/e^* mice do not consistently accumulate more UV signature mutations than Mc1r-proficient controls. Moreover, UV-irradiated skin from Mc1r-deficient Nras-mutant mice contains more proliferating melanocytes than Mc1r-proficient or Nras wildtype controls. Together, these findings indicate that MC1R suppresses melanomagenesis by restraining the UV-dependent expansion of NRAS-mutant melanocytes through mechanisms independent of pigmentation and UV-induced mutagenesis.

**Figure 1.**
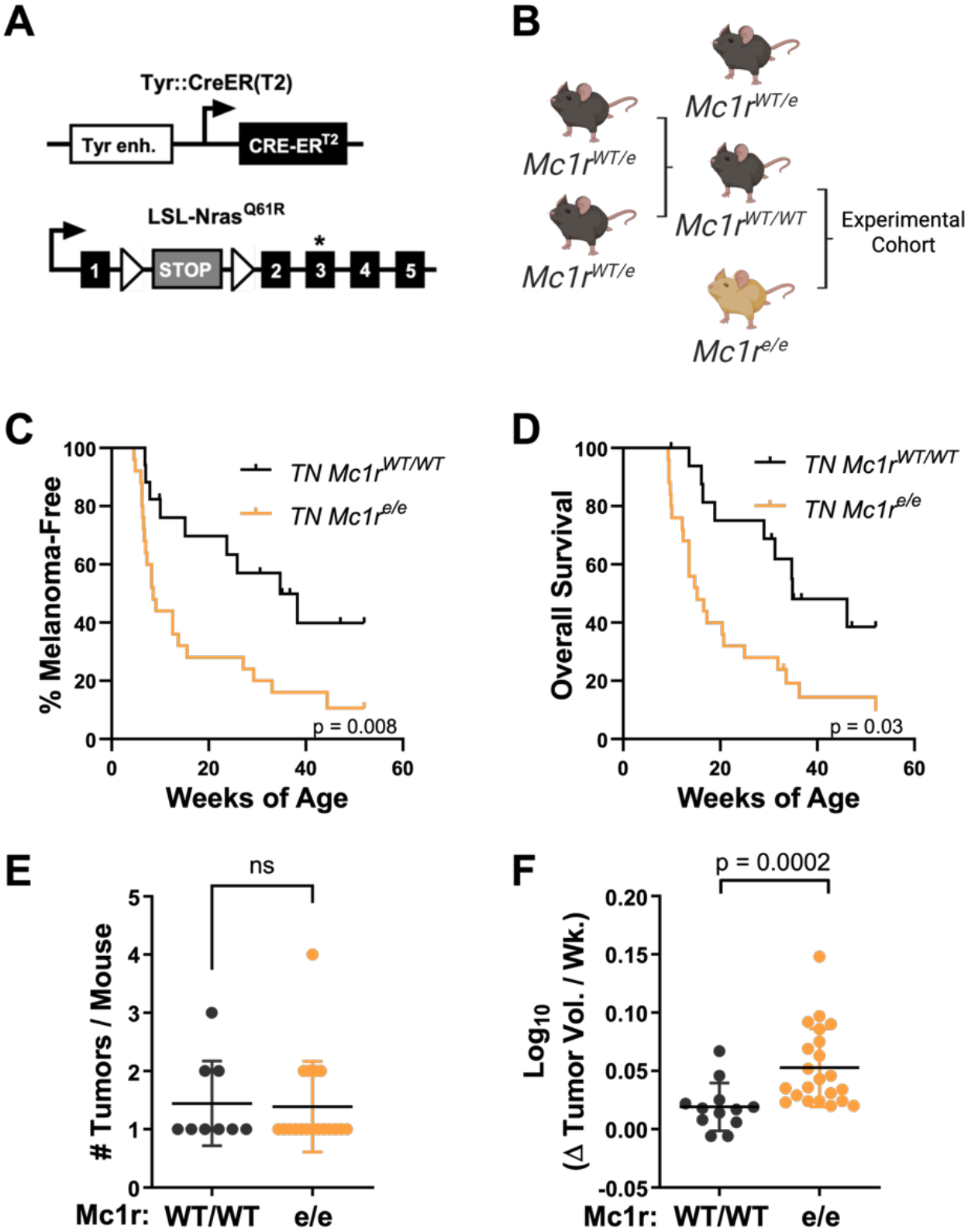
Mc1r functional deficiency accelerates UV-induced melanoma onset and tumor growth. **A.** Diagram of homozygous alleles in the *TN* mouse model. Alleles include a melanocyte-specific, tamoxifen-inducible CRE transgene (Tyr::CreRT2), an inducible, oncogenic *Nras^61R^* allele (*LSL-Nras^61R^*), and an endogenous loss of function *Mc1r* mutation (*Mc1r^e^*). **B.** Breeding scheme used to generate experimental cohorts of *Mc1r^WT^* and *Mc1r^e^ TN* mice. Mice heterozygous for the *Mc1r^e^* allele were not followed in this study. **C, D.** Kaplan-Meier curves showing the melanoma-free (**C**) and overall (**D**) survival of *Mc1r^WT^* and *Mc1r^e^ TN* mice exposed to a single 1.5 SED dose of solar radiation. Survival was compared among cohorts using log-rank tests. **E.** Average number of tumors per mouse at the experimental endpoint. Each dot represents a single mouse with mean +/− SD indicated. **F.** Average tumor growth rates for *Mc1r^WT^* and *Mc1r^e^ TN* mice. Each dot represents a single tumor with the mean ± SD indicated. Statistical significance for tumor burden and growth was determined by an unpaired t-test.

## Methods

### Animal Models and UV Irradiation

All animal research was performed in compliance with protocols approved by The Ohio State University’s Institutional Animal Care and Use Committee (Protocol # 2012A00000134). Animals were housed in temperature (72.5°F) and humidity (49%) controlled rooms with a 12-hour light cycle (lights on from 6 am to 6 pm). *TN* mice were previously backcrossed >7 generations to C57BL/6J (Kelly & Shpall, 1987). These animals were then bred to pheomelanotic C57BL/6J mice containing a spontaneous germline mutation in *Mc1r* (*Mc1r^e^*) that causes premature termination of the transcript and mimics the RHC phenotype (*Mc1r^e^*, Jackson Labs #000060;(Robbins et al., 1993a)). *Mc1r^WT^* and *Mc1r^e^ TN* mice, homozygous for *Tyr::CreER(T2)* and *LSL-Nras^Q61R^* were crossed to produce the experimental cohort (**Figure 1A**). The resulting pups were treated topically with 20 mM 4-hydroxytamoxifen (4-OHT) on postnatal days 1 and 2. On day 3, *Mc1r^WT/WT^* and *Mc1r^e/e^* mice were randomly assigned to receive 1.5 SED (standard erythemal dose) of solar radiation or ambient light. Solar radiation was delivered to the dorsal side of each mouse using a UV solar simulator with a 300 W Xenon Short Arc lamp (Solar light, Model 16S-300-009) and PMA2101S-UVS erythema sensor.

To establish a colony of albino and pheomelanotic Mc1r-deficient *TN* mice, *Mc1r^e/e^ TN* mice were bred to albino C57BL/6J mice containing a spontaneous, inactivating *Tyrosinase* mutation (*Tyr^2-cJ^*; Jackson Labs #000058). After birth, *Mc1r^e/e^Tyr^WT/WT^* and *Mc1r^e/e^Tyr^2-cJ/2-cJ^ TN* pups were treated with 4-OHT and UV or mock-irradiated as described above.

Treated pups were genotyped for the *Mc1r^e^* and *Tyr^2c-J^* alleles using PCR (*Mc1r^e^*: F: 5’-GGTGTCCAGTCTCTGCTTCCTGG-3’ and R: 5’-CATGTGGGCATACAGAATCGCC-3’ *Tyr^2-cJ^*: F: 5’*-*TGGCAAAAGAATGCTGCCCACC-3’ and R: 5’-TGCCTGAGCACTGGCAGGTC-3’) and confirmed by Sanger sequencing. Only homozygous eumelanotic (*Mc1r^WT/WT^*), pheomelanotic (*Mc1r^e/e^* or *Mc1r^e/e^Tyr^WT/WT^ ^e^*), and albino Mc1r-deficient (*Mc1r^e/e^Tyr^2-cJ/2-cJ^*) animals were euthanized for skin collection or monitored for tumor formation. Once discovered, tumors were measured daily with digital calipers (width x length) until the mouse met exclusion criteria (tumors diameter ≥ 1.6 cm or ulceration ≥ 2 mm). Upon euthanasia, tumor samples were harvested and divided in half. One portion was flash-frozen and stored at –80 °C for future processing. The other was fixed in 10% neutral buffered formalin for 18-24 hours and then transferred to 70% ethanol.

### Whole Exome Sequencing (WES) and Variant Analysis

Flash frozen tumor samples were ground into a fine powder under liquid nitrogen using a mortar and pestle and placed in 400 μl of Zymo Solid Tissue buffer. Samples were then incubated at 55 °C for 2 hours in the presence of 10 mg/mL Proteinase K before continuing with the Quick-DNA Miniprep Kit protocol for Solid Tissues (Zymo Research #D3024). DNA was quantified by Qubit and stored at –20°C. Indexed whole exome sequencing (WES) libraries were generated from tumors and pooled normal controls using the Kapa Hyper Prep (Kapa Biosystems #KK8500) and Agilent SureSelectXT Mouse All Exon (Agilent Technologies #G7550A) target enrichment systems. Splenic DNA derived from matched *Mc1r^WT/WT^* and *Mc1r^e/e^ TN* animals was used as a control. Indexed libraries were subjected to 150 base pair, paired-end sequencing on a NovaSeq6000.

Sequences were aligned to the mouse genome (mm10 build 38) using Burrows-Wheeler Aligner (BWA) version 0.7.15,(Li & Durbin, 2009) duplicates were removed using PICARD, and the reads were realigned around indels using GATK versions 2.1 and 4.1(McKenna et al., 2010). Variants (SNVs and indels) were called using Mutec2 (GATK version 4.1), VarScan2 (version 2.4), and Strelka2 (version 2.9)(Kim et al., 2018; Koboldt et al., 2012). Variants that were not detected by all three algorithms and those present in the Ensembl mouse variation database were filtered out of each dataset. The remaining variants were filtered for known single nucleotide polymorphisms (SNPs) using the BSgeenomee.Mmusculus.UCSC.mm10 reference genome (Bioconductor) and GenomicRanges-based overlap filtering (MutationalPatterns)(*Bioconductor – BSgenome.Mmusculus.UCSC.Mm10*, n.d.; *Package “MutationalPatterns,”* 2026). Filtered datasets were annotated with Variant Effect Predictor (VEP)(McLaren et al., 2016). SNVs from each tumor were classified into one of the 96 possible trinucleotide contexts using RStudio. The average number of alterations within each trinucleotide context was calculated for each *Mc1r^WT/WT^* and *Mc1r^e/e^* tumor. This average was then normalized to the frequency of each trinucleotide sequence in the mm10 exome. Total mutational burden and the prevalence of COSMIC UV Signature 7 were determined using MutationalPatterns(Blokzijl et al., 2018). Oncoprints were generated for deleterious mutations (annotated as “High” or “Moderate” by VEP) using the ComplexHeatmap oncoPrint function(*Chapter 7 OncoPrint | ComplexHeatmap Complete Reference*, n.d.). Raw data files are deposited in the Sequence Read Archive (SRA) under Bioproject #PRJNA1458088.

### Syngeneic Tumor Graphs

B16-F10 mouse melanoma cells (Potez et al., 2018) were cultured in B16 growth medium (RPMI supplemented with 10% FBS, 1% pen-strep, and 1% L-glutamine). OSUMMER.3 mouse melanoma cells (B. M. Murphy et al., 2023) were cultured in OSUMMER growth medium (DMEM supplemented with 10% FBS, 1% pen-strep, and 1% L-glutamine).

Melanoma-free, 4-OHT-naïve *Mc1r^WT/WT^* and *Mc1r^e/e^ TN* mice were injected subcutaneously with B16-F10 or OSUMMER.3 mouse melanoma cells at 7 weeks of age(Karamboulas et al., 2020). Prior to injection, cultured cells were trypsinized and resuspended at 5 x 10^5^ cells in 100 μl of 1X phosphate buffered saline (PBS). Upon reaching the study endpoint, B16-F10 and OSUMMER.3 melanomas were excised, weighed, mechanically chopped with surgical scissors, and enzymatically dissociated in 1X PBS supplemented with 0.25% Collagenase D (Millipore Sigma, 11088866001) and 10,000 units of DNase (Omega BioTek, #A122111QGPCSDA03) per milliliter. The resulting cell suspensions were passed through a 70 μm cell strainer followed by Ficoll gradient separation as described by the manufacturer (GE Healthcare FE18-0891-01). Cells were counted, pelleted at 500 X g for 5 minutes, and resuspended in 1X FACS buffer (1X PBS supplemented with 1% FBS) before staining.

### Immunofluorescence

*TN Mc1r^WT/WT^* and *TN Mc1r^e/e^* mice were assigned to one of three treatment groups: 1) 4-OHT without UV exposure, 2) UV exposure without 4-OHT, or 3) combined 4-OHT and UV exposure. On postnatal day 3, dorsal skin sections were harvested, fixed overnight in 10% neutral buffered formalin, and paraffin embedded. Skin sections (5 μm) were deparaffinized, rehydrated, and subjected to antigen retrieval in Tris-based antigen retrieval solution (pH 9.0; Vector Laboratories, H-3301) for 20 minutes using a pressure cooker. Skin sections were then blocked in 10% goat serum with 5% BSA for 1 hour and incubated for 1 hour at room temperature with primary antibodies directed against Ki67 (1:1000, Abcam, ab1667) and Sox10 (1:500, Proteintech, 66786-1). Following washes in PBS-T (1 x PBS plus 0.01% Tween 20), samples were incubated for 1 h at room temperature in Alexa Fluor 488 donkey anti-rabbit IgG (H+L) (1:500, Invitrogen, A21206) and Alexa Fluor 594 goat anti-mouse IgG (H+L) (1:500, Invitrogen, A11032) secondary antibodies. Slides were counterstained with DAPI for 10 minutes and mounted using Aqua-Mount mounting medium (Epredia, 13800). Three representative 20x fields were acquired for each sample using a Nanozoomer S60 scanner. Sox10– and Ki67-positive cells were quantified using the ImageJ Colocalization Object Counter plugin, with a minimum of 2,000 cells analyzed per tissue.

## Results

### MC1R functional deficiency enhances UV-accelerated NRAS-mutant melanoma formation

We used the *TN* mouse model to examine how functional Mc1r loss influences UV-dependent melanomagenesis. The *TN* model carries a melanocyte-specific, Cre-inducible *Nras^Q61R^* allele, and recapitulates the UV-enhanced progression of human nevi to melanoma (Akbani et al., 2015; Bauer et al., 2007b). *TN* mice were crossed with animals homozygous for a spontaneous germline *Mc1r* mutation (*Mc1r^e^*) that results in premature transcript termination, and RHC-like phenotype (**Figure 1A)** (*Mc1r* <e> *Spontaneous Allele Detail MGI Mouse (MGI:1856028)*, n.d.; Robbins et al., 1993b). The resulting *Mc1r^WT/e^ TN* mice were intercrossed to generate Mc1r-wildtype (*TN*, *Mc1r^WT/WT^*) and functionally deficient (*TN, Mc1r^e/e^*) experimental litters (**Figure 1B**). These pups were then treated topically with 4-hydroxytamoxifen (4-OHT) on postnatal days one and two to induce oncogenic Nras^Q61R^ expression, followed by exposure to a single, non-burning dose of solar UV on postnatal day 3. Tumor formation and growth rates were followed only in homozygous *Mc1r^WT^* and *Mc1r^e^* mice.

Consistent with the increased melanoma susceptibility associated with *MC1R* variants in humans, melanoma onset and cancer-specific mortality was accelerated in *Mc1r^e/e^ TN* mice (**Figure 1C, D**). While *TN* animals developed a similar number of melanomas regardless of *Mc1r* status (**Figure 1E**), tumors lacking functional Mc1r grew significantly faster (**Figure 1F**). Thus, the *Mc1r^e^* allele accelerates UV-induced melanoma onset.

### Enhanced melanoma susceptibility in Mc1r-deficient *TN* mice occurs independently of increased mutational burden

Pheomelanin has been implicated as an endogenous source of DNA damage in melanoma. It promotes Braf-mutant melanomagenesis in mice in the absence of UV exposure and, following UV exposure, contributes to the formation of mutagenic dark CPDs (Mitra et al., 2012; Premi et al., 2015). We therefore asked whether pheomelanin-associated DNA damage contributes to melanoma development through increased mutagenesis and leaves a detectable mutational footprint. We used whole-exome sequencing (WES) to compare the mutational burdens and profiles of growth-matched *Mc1r^WT/WT^* and *Mc1r^e/e^* melanomas (n = 5/group). We observed no consistent increase in single nucleotide variants (SNVs), insertions/deletions (indels), or transition and transversion mutations in *Mc1r^e/e^* versus *Mc1r^WT/WT^ TN* melanomas (**Figure 2A**). Moreover, no specific gene or functional ontologies were preferentially altered in the *Mc1r^e/e^ TN* melanomas (**Supplemental Table 1-2**). In neither genotype was melanoma onset associated with total mutational burden (Mc1r^e/e^: r = 0.002 p = 0.941; Mc1r^WT/WT^: r = 0.029 p = 0.785) or the number of C>T transitions (Mc1r^e/e^: r = 0.007 p = 0.8924; Mc1r^WT/WT^: r = 0.016, p = 0.8409) These results suggest that mutational burden alone does not predict tumor onset, arguing against increased overall mutagenesis as the primary driver of accelerated melanoma development in pheomelanotic mice.

**Figure 2.**
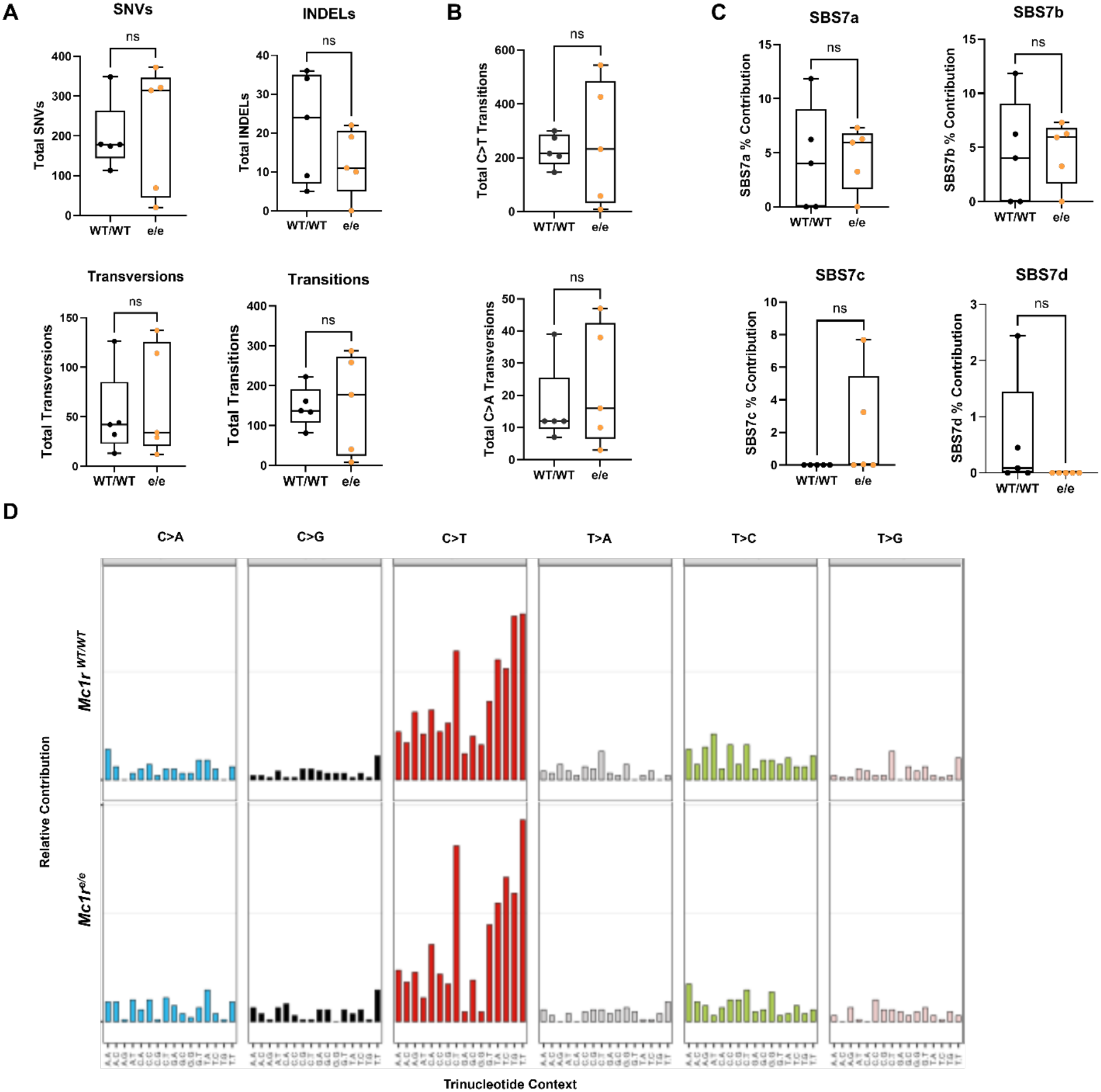
Accelerated melanoma onset in *Mc1r^e/e^ TN* mice occurs without consistent increases in UV mutagenesis. **A, B.** Total number of (**A**) single nucleotide variants (SNVs), insertions and deletions (indels), transversions, transitions, and (**B**) C>T and C>A mutations in melanomas from UV-irradiated *Mc1r^WT/WT^* and *Mc1r^e/e^ TN* mice. **C.** Frequency of UV-associated COSMIC SSB7 mutational signatures. Each dot represents a single tumor, with group mean ± SD indicated. Statistical significance was determined using a Mann-Whitney test. **D.** Bar graphs depicting the average frequency of mutations identified in melanomas from UV-irradiated *Mc1r^WT/WT^* and *Mc1r^e/e^ TN* mice.

To determine whether pheomelanin instead influences the nature of mutations acquired, we next examined UV-associated mutation classes and sequence contexts. We first examined C>T transitions at dipyrimidine sites, a hallmark of UV-induced DNA damage (Brash, 2014). Dipyrimidine-associated C>T substitutions were not consistently increased in *TN Mc1r^e/e^* melanomas (**Figure 2B**). Likewise, G>T (C>A) transversions, commonly attributed to UV-induced guanine oxidation (Chiorcea-Paquim, 2022; Kumar et al., 2022), were not consistently enriched across *TN Mc1r^e/e^* melanomas (**Figure 2B**), and no CC>TT point mutations were detected in either genotype.

Having observed no consistent genotype-specific differences in individual mutation classes, we next assessed broader mutational patterns. *Mc1r^e/e^* and *Mc1r^WT/WT^ TN* melanomas showed comparable contributions of UV-associated COSMIC mutational signatures (SBS7a-d;(Alexandrov et al., 2013; Forbes et al., 2017);(**Figure 2C**) and similar trinucleotide mutation profiles (**Figure 2D**). Collectively, these analyses revealed no consistent increase or shift in UV-associated mutagenesis in Mc1r-deficient melanomas, suggesting that accelerated melanoma onset cannot be explained solely by differences in UV-induced mutational burden or mutational spectrum.

### Melanin production is not required for accelerated melanoma onset in Mc1r-deficient *TN* mice

The absence of a detectable pheomelanin-associated mutational phenotype suggested that increased UV mutagenesis cannot fully account for the accelerated melanoma onset in Mc1r-deficient mice. However, Mc1r-deficiency could promote melanoma through mechanisms not captured by tumor mutational profiles, including oxidative stress associated with pigment synthesis(Portillo-Esnaola et al., 2021; Tanaka et al., 2018b). We therefore asked whether melanin synthesis itself is required for the accelerated melanoma phenotype. To address this question, we intercrossed *Mc1r^e/e^ TN* mice heterozygous for the albino *Tyr^c^* allele. This strategy generated experimental litters of pheomelanotic (*Mc1r^e/e^;Tyr^WT/WT^*) and albino (*Mc1r^e/e^;Tyr^2-cJ/2-cJ^*) *TN* mice with Mc1r functional deficiency (**Figure 3A, B**). Pups from these litters were treated with 4-OHT and UV irradiated as described in our initial experiment. Remarkably, melanoma onset and cancer-specific survival were indistinguishable between UV-irradiated albino and pheomelanotic *Mc1r^e/e^ TN* mice (**Figure 3C, D**). Tumor burden and growth rates were also comparable between groups (**Figure 3E, F**). Thus, the accelerated melanoma phenotype associated with Mc1r deficiency persists in the absence of melanin synthesis.

**Figure 3.**
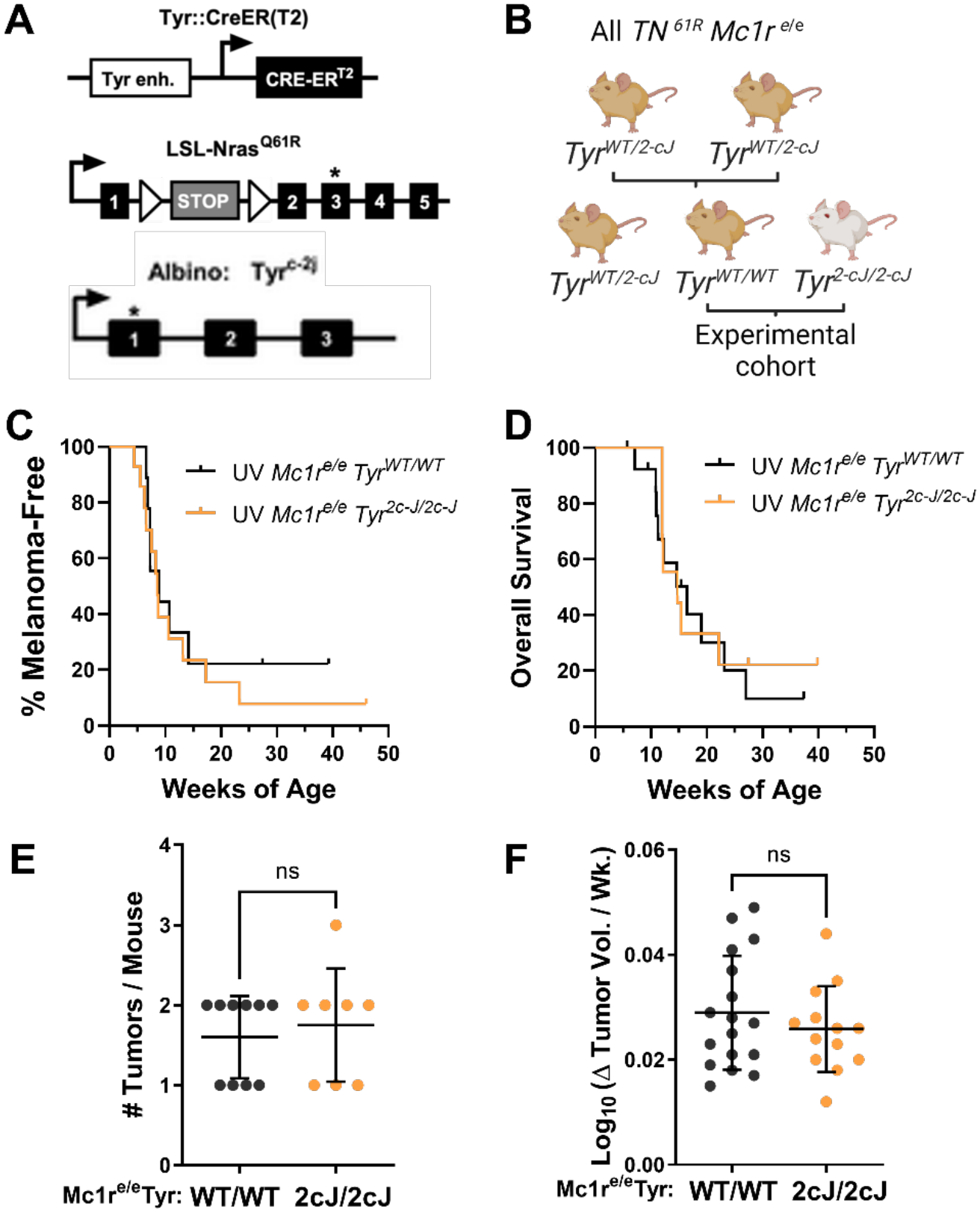
Accelerated melanoma onset in *Mc1r^e/e^ TN* mice is not dependent on melanin production. **A.** Diagram of homozygous alleles in the *TN* mouse model. Alleles include a melanocyte-specific, tamoxifen-inducible CRE transgene (Tyr::CreRT2), an inducible, oncogenic Nras^61R^ allele (*LSL-Nras^61R^*), an endogenous loss of function *Mc1r* mutation (*Mc1r^e^*) and an inactivating *tyrosinase* gene mutation (G291T; *Tyr^c-2j^*). **B.** Breeding scheme used to generate experimental cohorts of albino and pheomelanotic *Mc1r^e/e^ TN* mice. **C, D.** Kaplan-Meier curves showing the melanoma-free (**C**) and overall (**D**) survival of albino (*Tyr^2-cJ/2-cJ^*) and pheomelanotic (*Tyr^WT/WT^*) *Mc1r^e/e^ TN* mice exposed to a single dose of UV radiation. Survival was compared between groups using log-rank tests. **E.** Average number of tumors per mouse at the experimental endpoint. Each dot represents a single mouse with the group mean ± SD indicated. **F.** Average tumor growth rates for *Mc1r^WT^* and *Mc1r^e^ TN* mice. Each dot represents a single tumor with the group mean ± SD indicated. Statistical significance for tumor burden and growth was determined using unpaired t-tests.

### Functional loss of Mc1r in the tumor microenvironment does not promote syngeneic melanoma growth

MC1R is expressed across multiple melanoma-associated stromal cell types, including immune cells, endothelial cells, keratinocytes and fibroblasts, where it may exert diverse functional roles (Böhm et al., 2006; Chakraborty et al., 1999; *MC1R Protein Expression Summary – The Human Protein Atlas*, n.d.). Accordingly, the accelerated melanoma onset seen in UV-irradiated *Mc1r^e/e^ TN* mice may be mediated by tumor extrinsic influences stemming from germline loss of Mc1r function. To determine whether Mc1r functional deficiency in the microenvironment contributes to enhanced tumor growth, we subcutaneously injected tumor-free, *Mc1r^WT/WT^* and *Mc1r^e/e^ TN* mice with syngeneic OSUMMER.3 (amelanotic) or B16 (pigmented) melanoma cells. Tumor growth kinetics and final tumor weights were comparable between Mc1r-wildtype and –functionally deficient recipients of either cell line (**Figure 4A-H**). Collectively, these results suggest that tumor cell-intrinsic mechanisms contribute to accelerated melanoma development in *TN* mice lacking Mc1r function.

**Figure 4.**
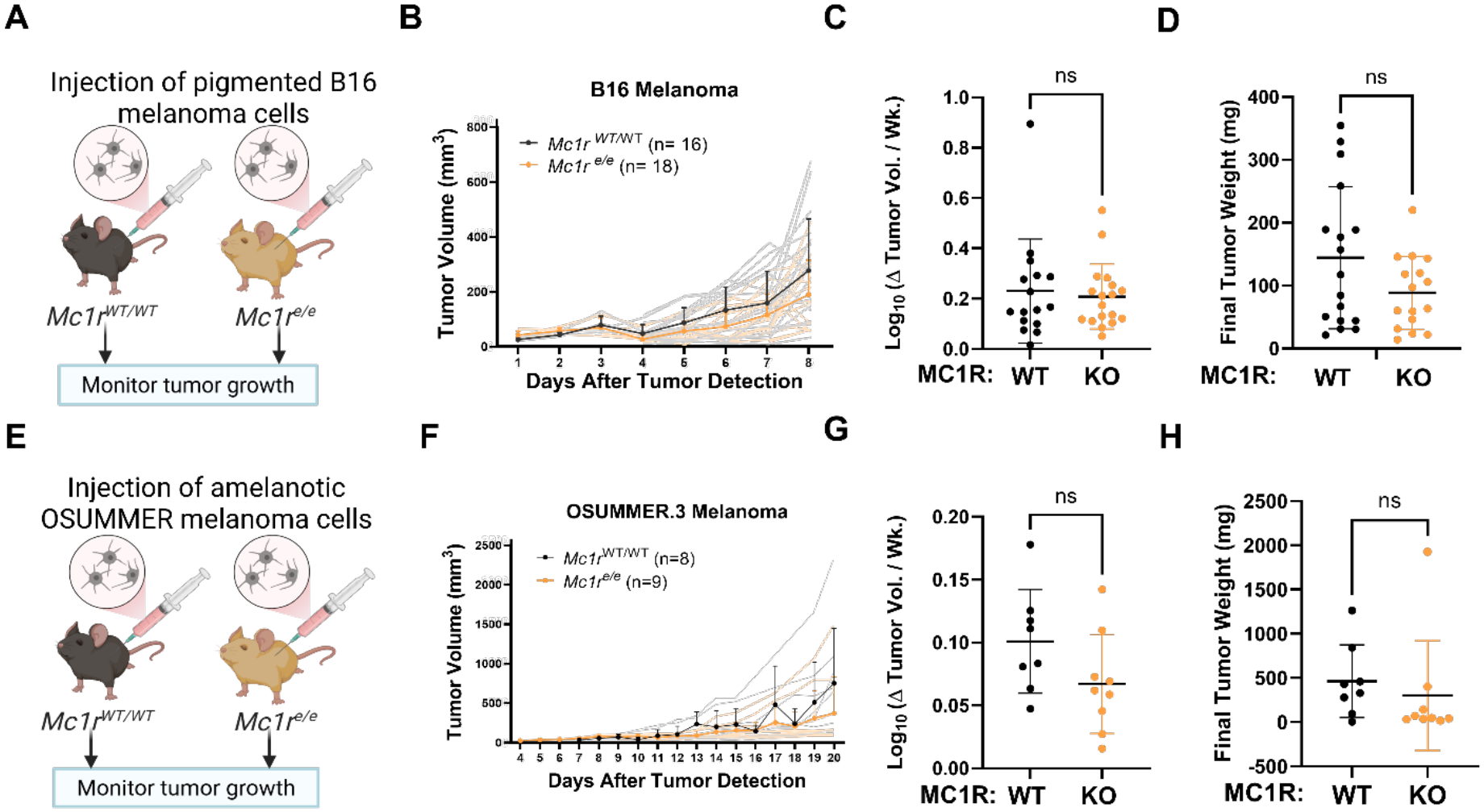
Pigmented and amelanotic melanoma cell lines do not grow faster in *Mc1r^e/e^* mice. **A.** Diagram of experimental scheme used to generate cohorts of *Mc1r^WT/WT^* or *Mc1r^e/e^ TN* mice injected with B16 melanoma cells. **B.** Individual B16 tumor volumes shown in light grey (injected into *Mc1r^WT/WT^*) or muted yellow (injected into *Mc1r^e/e^*) and mean ± SD shown in black and dark yellow. **C, D.** Average tumor growth rate (**C**) and final tumor weight (**D**) for B16 melanoma cells injected into *Mc1r^WT/WT^* or *Mc1r^e/e^ TN* mice. Each dot represents a single tumor, with mean ± SD shown. Growth rates and final tumor weights were compared using an unpaired t-test. **E.** Diagram of experimental scheme used to generate cohorts of *Mc1r^WT/WT^* or *Mc1r^e/e^ TN* mice injected with OSUMMER.3 melanoma cells. **F.** Individual OSUMMER.3 tumor volumes shown in light grey (injected into *Mc1r^WT/WT^*) or muted yellow (injected into *Mc1r^e/e^*), and mean ± SD shown in black and dark yellow. **G, H.** Average tumor growth rate (**G**) and final tumor weight (**H**) for OSUMMER.3 cells injected into *Mc1r^WT/WT^* or *Mc1r^e/e^ TN* mice. Each dot represents a single tumor, with mean ± SD shown. Growth rates and final tumor weights were compared using unpaired t-tests.

### UV radiation is required for the accelerated melanoma onset in *TN* mice lacking Mc1r function

The lack of a detectable effect of *Mc1r* deficiency on melanoma growth in transplantation studies prompted us to revisit the requirement for UV exposure in the accelerated melanoma phenotype. To test this idea, we induced oncogenic Nras expression in *Mc1r^WT/WT^, Mc1r^e/e^* and *Mc1r^e/e^Tyr*^2c-J/2c-J^ *TN* mice as described in our original experiments (**Figure 1**), but withheld UV irradiation. In the absence of UV exposure, melanoma onset, tumor burden, and tumor growth rates were comparable between Mc1r-wildtype and –functionally deficient mice, contrasting with the pronounced differences seen after UV irradiation (**Figure 5A-C vs. Figures 1 & 3**). Thus, *Mc1r* deficiency is insufficient to accelerate melanoma development in the *TN* model and requires UV exposure to confer this phenotype. Together with the absence of a consistent increase in UV-associated mutagenesis, these findings support a model in which non-mutagenic, UV-dependent mechanisms contribute to accelerated melanoma development in *Mc1r*-deficient *TN* mice.

**Figure 5.**
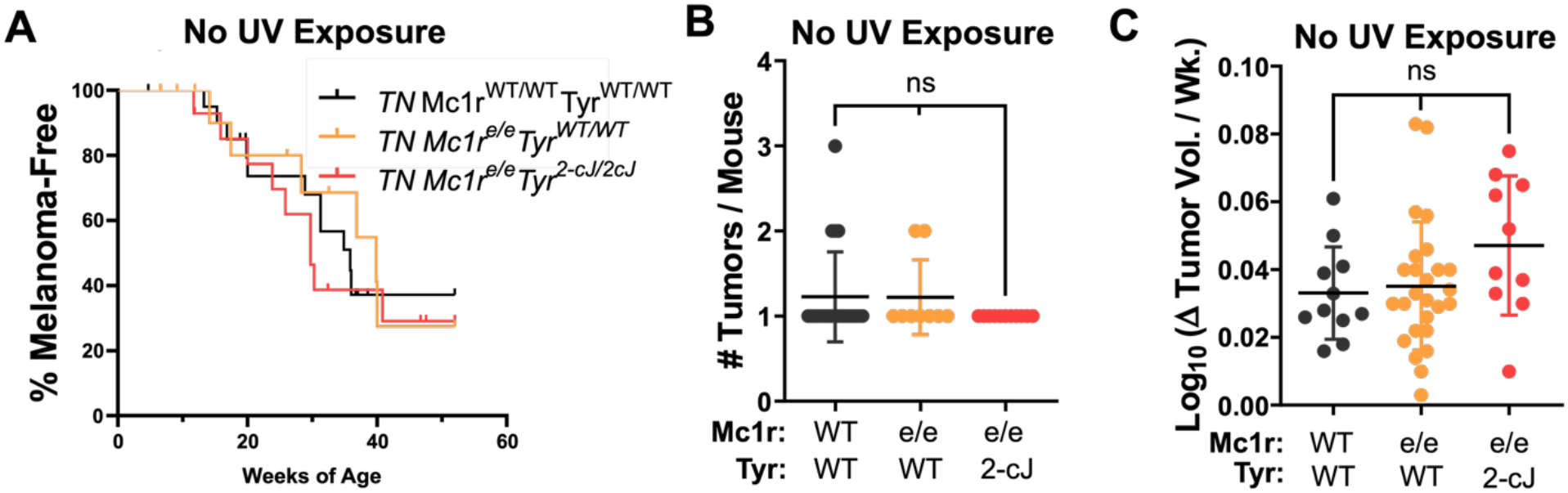
Functional Mc1r loss does not accelerate *TN* melanoma onset or tumor growth in the absence of UV exposure. **A.** Kaplan-Meier curve showing the melanoma free survivals of *Mc1r^WT/WT^*, *Mc1r^e/e^* and *Mc1r^e/e^Tyr^2-cJ/2-cJ^ TN* mice exposed to mock UV-irradiation. Survival was compared among cohorts using log-rank tests. **B.** Average number of tumors per mouse at the experimental endpoint. Each dot represents a single mouse with mean +/− SD indicated. **C.** Average tumor growth rates for *Mc1r^WT/WT^*, *Mc1r^e/e^* and *Mc1r^e/e^Tyr^2-cJ/2-cJ^ TN* mice. Each dot represents a single tumor with the mean ± SD indicated. Statistical significance for tumor burden and growth was determined using unpaired t-tests.

### Mc1r loss cooperates with oncogenic signaling and UV to promote melanocyte proliferation

UV radiation induces mitogenic paracrine and autocrine signals that regulate melanocyte proliferation, melanogenesis, and survival (Chen et al., 2014). Since accelerated melanoma onset was observed only in UV-irradiated *Mc1r^e/e^ TN* mice, we asked whether melanocyte frequency and proliferation were associated with UV exposure alone, oncogene activation alone, or a combination of both stimuli. We harvested dorsal skin samples from postnatal day three *Mc1r^WT/WT^* and *Mc1r^e/e^ TN* mice treated with: 1) 4-OHT alone, 2) UV exposure alone, or 3) a combination of 4-OHT and UV exposure. Melanocyte frequency (Sox10+) and proliferation (Ki67+) were quantified by immunofluorescence staining.

Neither UV exposure nor oncogene activation independently increased melanocyte proliferation or frequency in Mc1r-deficient skin (**Figure 6A-C**). In contrast, combined UV exposure and oncogenic NRAS activation nearly doubled melanocyte frequency and significantly increased melanocyte proliferation in *Mc1r^e/e^*, but not *Mc1r*^WT/WT^, skin (**Figure 6A-C**). Thus, the proliferative phenotype associated with Mc1r loss emerged only when UV exposure and oncogenic NRAS activation occurred together, mirroring the conditions under which accelerated melanomagenesis develops in *Mc1r*-deficient mice. These findings support a model in which MC1R restrains the expansion of oncogene-bearing melanocytes exposed to UV-induced proliferative stimuli.

**Figure 6.**
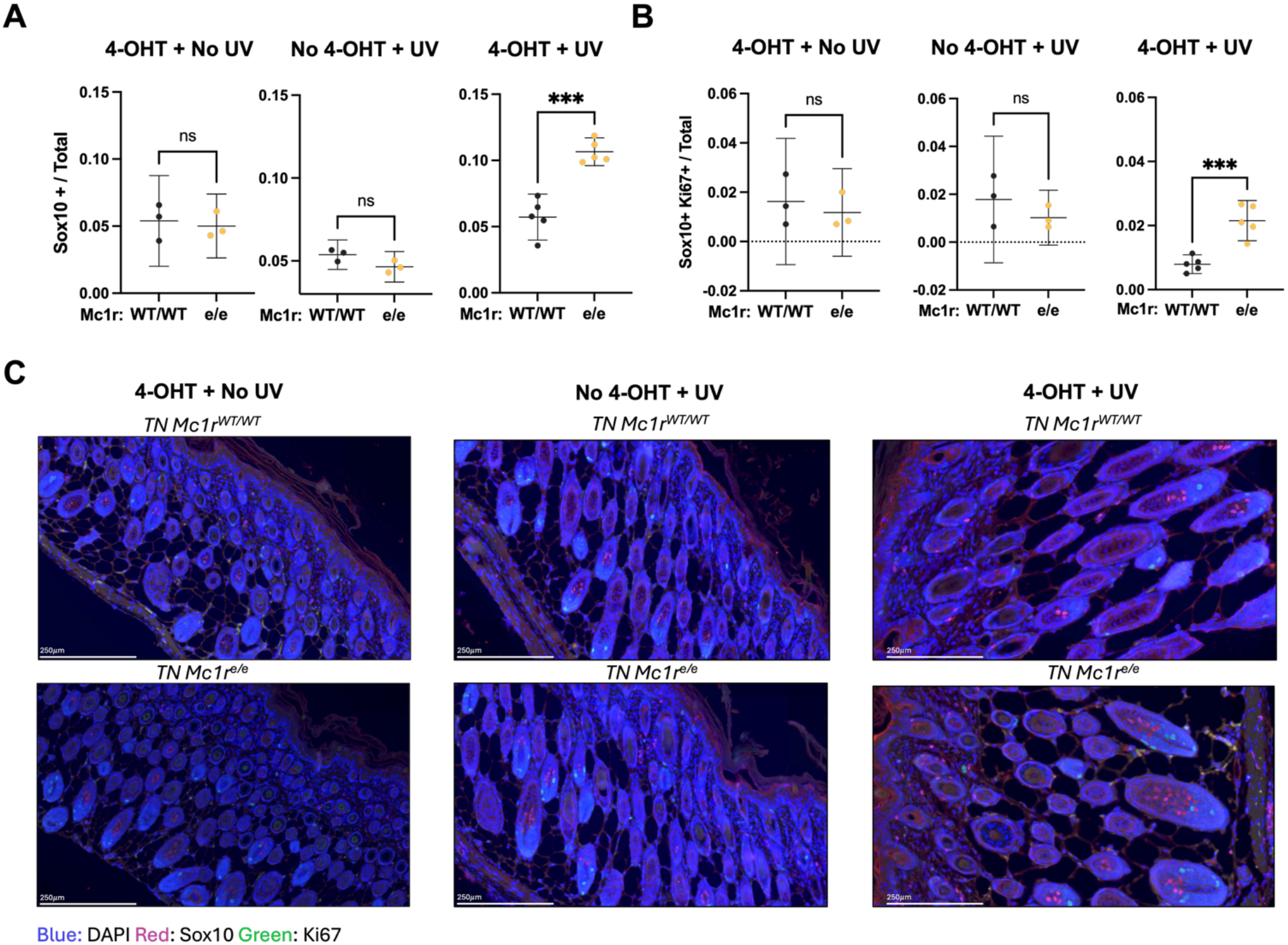
UV radiation and oncogenic Nras activation cooperate to increase melanocyte frequency and proliferation in Mc1r-deficient skin. **A.** Quantification of Sox10+ melanocytes in postnatal day 3 dorsal skin samples from *Mc1r*^WT/WT^ and *Mc1r*^e/e^ *TN* mice treated with UV alone (left), 4-OHT alone (middle), or both 4-OHT and UV (right). Each dot represents cell counts from at least 3 fields per animal. Melanocyte abundance is reported as the percentage of SOX10+ cells over total DAPI+ cells. Error bars represent mean ± SD. **B.** Quantification of proliferating melanocytes (Ki67+, Sox10+) in skin sections from the mice described in panel A. Error bars represent mean ± SD. **C.** Representative immunofluorescence images of Sox10 and Ki67 staining in the skin sections quantified in panel B. Scale bars = 250 μm. For panels A-B, Statistical significance was determined by an unpaired t-test. ***p < 0.001.

## Discussion

Our results identify a previously unrecognized, pigment-independent function of Mc1r in suppressing melanomagenesis. While impaired photoprotection is widely considered the primary driver of MC1R-associated melanoma risk, accelerated melanomagenesis in Mc1r-deficient *TN* mice cannot be explained by consistent changes in mutational burden, mutational spectrum, or the genetic pathways altered during tumor development. Instead, Mc1r deficiency enhances the proliferative response of oncogenic melanocytes to possible UV-induced mitogenic signals, providing a mechanistic explanation for accelerated melanoma onset in the absence of consistent increases in UV mutagenesis. Notably, increased melanocyte proliferation was not observed following UV exposure alone or oncogene activation alone but emerged only when both stimuli occurred together. These observations indicate that MC1R normally restrains the UV-dependent expansion of oncogene-bearing melanocytes, thereby limiting melanoma development. Our findings do not diminish the importance of eumelanin-mediated photoprotection but instead identify an additional tumor-suppressive function of MC1R relevant to melanoma prevention. More broadly, these findings suggest that strategies aimed solely at enhancing eumelanin-mediated photoprotection in individuals carrying RHC-associated MC1R variants may be insufficient to fully mitigate melanoma risk.

The selective expansion of oncogenic melanocytes observed in UV-exposed Mc1r-deficient skin provides a plausible cellular mechanism for accelerated melanoma formation. Increased melanocyte proliferative capacity is associated with nevus formation and melanoma development (Shreberk-Hassidim et al., 2023), while escape from oncogene-induced senescence (McNeal et al., 2021) through the disruption of tumor suppressor pathways such as *CDKN2A* promotes malignant progression (Sviderskaya et al., 2002; Zeng et al., 2018). More broadly, enhanced proliferative capacity contributes to genomic instability, altered cell cycle control, and metabolic reprogramming that facilitates oncogenic transformation and tumor evolution across multiple cancer types (Buccitelli et al., 2017; Czernilofsky et al., 2026; Dai et al., 2026; Wang et al., 2026). Consistent with our findings, a non-mutagenic dose of UV radiation is sufficient to induce activation of quiescent melanocyte stem cells to promote melanomagenesis independent of DNA-mutagenesis (Moon et al., 2017). Together, these observations support a model in which enhanced proliferation of oncogenic melanocytes contributes directly to accelerated melanoma development in Mc1r-deficient mice.

Several caveats should be considered when interpreting these findings. *TN* mice were exposed to solar UV radiation early in development, when pigmentation is still evolving and eumelanin-mediated photoprotection may vary among (Weiss et al., 2023). This variability may contribute to the lack of consistent increases in UV mutagenesis among *Mc1r^e/e^ TN* tumors. In addition, the size of our WES cohort limits our ability to detect subtle effects of Mc1r loss on mutation burden or UV mutational signatures. Power calculations indicate that substantially larger cohorts (n > 300 tumors per group; α=0.05/2; Wilcoxon test) would be required to reliably detect modest, genotype-dependent differences in UV-mutagenesis. These considerations suggest that increased melanocyte proliferation and UV mutagenesis may act cooperatively in human MC1R deficiency to promote melanoma development.

Our findings are consistent with previous reports describing pigment-independent roles of MC1R in melanocyte proliferation, and transformation (Wolf Horrell et al., 2016). However, other studies report that melanoma development in Braf-mutant mouse models depends on the presence of pheomelanin, as albino *Mc1r^e/e^ Braf^CA/CA^* animals are protected from tumor development in the absence of UV exposure(Mitra et al., 2012b). In contrast, studies of UV-induced HGF-driven melanoma found that *Mc1r^e/e^* mice fail to develop tumors(Wolnicka-Glubisz et al., 2014). These findings suggest that the relative contributions of UV exposure, pigment-dependent mechanisms, and pigment-independent mechanisms in MC1R driven melanomagenesis may vary with cellular context and oncogenic driver.

Although our study identifies a melanocyte-intrinsic mechanism associated with accelerated melanoma onset, contributions from the broader skin microenvironment cannot be excluded. MC1R-deficient keratinocytes and immune cells may further influence melanoma risk through altered UV-induced paracrine signaling or immune regulation (Bode & Dong, 2003; Hirobe, 2005; López-Camarillo et al., 2012). Determining how these cell-intrinsic and microenvironmental mechanisms intersect will be important for understanding the full spectrum of melanoma susceptibility associated with MC1R loss.

The mechanisms underlying increased proliferative capacity in MC1R-deficient melanocytes remain poorly understood. Because the proliferative phenotype emerged only in the presence of UV exposure and oncogenic signaling, pathways that regulate growth factor responses and melanocyte cell state represent particularly attractive candidates. One possibility is that MC1R deficiency promotes melanocyte proliferation through increased MAPK signaling. Melanocytes harboring RCH-associated *MC1R* variants retain MAPK-ERK activity despite impaired cAMP signaling (Cerdido et al., 2023b; Herraiz et al., 2011), and sustained ERK activation promotes proliferation by stabilizing short-lived transcription factors such as c-Fos (L. O. Murphy et al., 2002). Consistent with this model, c-Fos phosphorylation promotes proliferation, transformation and epithelial-to-mesenchymal transition in a variety of cellular contexts (Bitla et al., 2023). Additional evidence suggests that cAMP-independent MC1R signaling activates ERK through c-KIT transactivation (Herraiz et al., 2011). Pharmacological or siRNA-mediated inhibition of c-KIT abolishes ERK activation downstream of MC1R, while α-MSH fails to activate ERK in melanoma cells lacking cKIT expression (Herraiz et al., 2011).

Alternatively, functional loss of MC1R may alter melanocyte cell state. Reduced MC1R-mediated cAMP signaling suppresses expression of Microphthalmia-Associated Transcription Factor (MITF), a central regulator of melanocyte differentiation, survival, and melanogenesis (Hsiao & Fisher, 2014; Lee et al., 2013; Levy et al., 2006). High MITF expression is associated with differentiation and cell cycle arrest, whereas low or intermediate levels are linked to increased proliferative capacity and invasive phenotypes (Carreira et al., 2006). Moreover, MC1R-deficiency has been reported to stabilize proto-oncogenic transcription factors like c-Fos (L. O. Murphy et al., 2002), further supporting a role for MC1R in regulating melanocyte state. These changes in gene expression may promote inappropriate cell cycle progression and pro-proliferative programs in melanocytes (Cronin et al., 2013; Dilshat et al., 2021; Hung et al., 2025; Saladi et al., 2010).

These mechanisms are not mutually exclusive and may act together to promote the expansion of oncogenic melanocytes following UV exposure. Defining the upstream pathways governing increased proliferation in Mc1r-deficient melanocytes, as well as the downstream consequences for melanocyte biology and transformation, will be important for understanding how MC1R deficiency cooperates with UV-induced and oncogenic signaling to promote melanomagenesis.

Collectively, our findings support a model in which MC1R functions not only as a regulator of pigmentation but also as a suppressor of UV-dependent oncogenic melanocyte expansion. Loss of Mc1r enhances melanocyte proliferation only in the context of concurrent UV exposure and oncogenic signaling, thereby increasing melanoma susceptibility. These results highlight the importance of non-canonical, protective functions of MC1R and suggest that strategies targeting aberrant melanocyte proliferation may complement approaches focused on UV protection and pigment restoration.

## Acknowledgements

The authors thank Charles (Hank) Adelman for his careful review of the manuscript and constructive suggestions, and Rachel Lew, Noah Lepola, Fred Meckler and Samuel Grondin for technical assistance and valuable discussions throughout the study.

## Conflicts of interest

V.P., E.G., B. M. M., M.B, C.J.B. and R.L.J. declare no competing conflicts of interest. J.H.Z. is a consultant and receives funding from the following companies: Tanabe Pharma, Arcutis Pharma, AmorePacific, Opticeuticals and Kiehl’s. B.M.M and C.E.B receive licensing fees from EMD Millipore related to the sale of OSUMMER cell lines.

## Data availability

Genomic data are publicly available in the NCBI Sequence Read Archive (SRA) under Bioproject #PRJNA1458088.

## Funding

This work was supported by the National Institutes of Health (R01 CA237213 to C.E.B. and R01 CA237213-S1 to V. P.) and the American Cancer Society (Research Scholar Grant RSG-24-1319233-01-DMC, https://doi.org/10.53354/ACS.RSG-24-1319233-01-DMC.pc.gr.222018 to R.L.J. and ACS Postdoctoral Fellowship; PF-25-1516299-01-PFCDET; https://doi.org/10.53354/ACS.PF-25-1516299-01-PFCDET.pc.gr.238180 to B.M.M.). J.H.Z was funded by (RO1AR077664), the Vision of Children Foundation, and the National Organization for Albinism and Hypopigmentation.

